# Size-Dependent Regulation of the *cdc25* Promoter

**DOI:** 10.64898/2026.12.14.773956

**Authors:** Maire Murphy, Makoto Ohira, Samirul Bashir, Nuria García Martínez-Illescas, Nicholas Rhind

## Abstract

Size-dependent expression of cell-cycle regulators is believed to be a key strategy for maintaining cell-size homeostasis. However, how size-dependent expression is achieved is not generally understood. In the fission yeast *Schizosaccharomyces pombe*, Cdc25, a central inducer of mitosis, is expressed in a size-dependent manner, with its concentration increasing linearly with size. Although it is known that Cdc25 is regulated at the transcriptional level, whether transcript accumulation is controlled at the level of transcriptional initiation, and what mechanism might be employed, have been unclear. Here we show that the *cdc25* promoter is required for size-dependent expression, implying regulation of transcriptional initiation. Moreover, the promoter contains conserved motifs associated with Forkhead-family transcription factors. Deletion of a subset of these motifs, or of the Fkh2 or Sep1 transcription factors, which bind the *cdc25* promoter, abrogate the size-dependence of Cdc25 expression. These results provide a framework for understanding the biochemical mechanisms for size-dependent protein expression.

## Introduction

How cell regulate their size is an enduring mystery of cell biology (Amodeo and Skotheim, 2016; Rhind, 2021). Eukaryotes generally use a size-checkpoint strategy, in which cells are held at the G1/S and/or G2/M transitions until they reach a preset size threshold. Such a strategy requires that there be a biochemical difference between small cells, which are not able to pass the cell-cycle transition, and large cells, which are. One widely proposed mechanism by which large and small cells can be biochemically distinguished is size-dependent expression of cell-cycle regulators, proteins referred to as sizers (Schmoller and Skotheim, 2015; Rhind, 2021). The change in concentration of sizers prevents small cells from progressing in the cell cycle, but allows progression of large cells. Sizers can be diluted inhibitors, which decrease in concentration as cells grow (subscale) thus blocking progression in small cells, or accumulating activators, which increase in concentration as cells grow (superscale) thus driving progression in large cells. A number of sizers have been proposed across eukaryotes. However, with the exception of plant G1 size control (D’Ario et al., 2021), the mechanisms of their size-dependent expression is unknown.

How sizers are expressed in a size-dependent manner is a fundamentally interesting question because most proteins maintain a constant concentration as cells grow (Schmoller and Skotheim, 2015; Rhind, 2021). Protein concentration homeostasis is maintained by competition for RNA pol II (Sun et al., 2020; Swaffer et al., 2023). As cells increase in size, the number of pol II molecules likewise increases, increasing the strength of all promoters across the genome in proportion with cell size. This scaling of promoter strength with cell size maintains a constant concentration of mRNA as cell grow, which translates into a consistent concentration of protein.

How some proteins escape this concentration homeostasis is not generally understood. The KRP4 CDK inhibitor of the thale cress *Arabidopsis thaliana* is proposed to subscale because a fixed number of KRP4 molecules bind to condensed chromosomes during mitosis and the rest are degraded (D’Ario et al., 2021). This situation results in each G1 cell inheriting a fixed number of KRP4 molecules, independent of size. This amount of KRP4 is then diluted as the cell grows, until the G1/S transition is triggered when the concentration of KRP4 falls below a critical level. Whi5, a G1 transcriptional inhibitor in the budding yeast *Saccharomyces cerevisiae*, is another well studied diluted inhibitor, which is also inherited by G1 cells in a size-independent manner (Schmoller et al., 2015). Budding yeast G1 cells inherit a fixed amount of Whi5, independent of cell size, because the activity of the *WHI5* promoter does not scale with cell size, although how it avoids increasing in strength as the number of pol II molecules increase in larger cells is unclear (Kim et al., 2026). No mechanisms for how accumulating activators could superscale have been proposed.

The fission yeast *Schizosaccharomyces pombe* regulates its size primarily at the G2/M transition (Fantes, 1977; Fantes and Nurse, 1978). The rate-limiting step for entry into mitosis in fission yeast is the dephosphorylation of tyrosine 15 of Cdk1 (Gould and Nurse, 1989). Therefore, mitotic timing, and subsequently cell-size homeostasis, is controlled by a balance between the activities of Wee1, the kinase that phosphorylates Cdk1-Y15, and Cdc25, the phosphatase that dephosphorylates it. Cdc25 concentration increases linearly with size, making it an attractive candidate for an accumulating activator that could be involved in fission yeast size control (Keifenheim et al., 2017). In fact, size control in fission yeast involves more players that just Cdc25 (Miller et al., 2023; Bashir et al., 2026). Nonetheless, the mechanism of size-dependent expression of Cdc25 is an important, unaddressed question.

We previously determined that Cdc25 is regulated transcriptionally—its mRNA levels scale with size (Keifenheim et al., 2017). However, whether that mRNA regulation is due to increased synthesis, or increased half life, of transcripts in large cells was unknown. Here we show that the *cdc25* promoter is required for its size-dependent expression, suggesting that size-dependence is due to regulation of transcriptional initiation. The promoter contains a series of conserved Forkhead transcription factor binding sites and that deletion of a subset those sites renders *cdc25* expression size-independent. Moreover, deletion of Fkh2 or Sep1, fission yeast Forkhead transcription factors that binds the *cdc25* promoter, also abrogates the size dependence of *cdc25* transcription. Although these results do not demonstrate a mechanism by which the *cdc25* promoter is regulated in a size-dependent manner, they identify the key players in the process and provide a foundation for proposing and testing models of size-dependent regulation.

## Results

### Cdc25 is Expression in a Regulated by Cell Size

We previously showed that Cdc25 and its transcript increase in concentration in correlation with cell size (Keifenheim et al., 2017). However, because size and time are correlated as cells grow, it was not clear if the increase in Cdc25 expression was driven by increasing size or passing time. To deconvolve size and time, we measured by fluorescence microscopy the levels of an endogenously-expressed Cdc25-NeonGreen fusion in asynchronous cultures of cells that were grown in different size ranges, decoupling the correlation between size and time. These different-sized cultures were obtained by expressing Wee1 at various levels from the ZEV β-estradiol-regulated promoter (Ohira et al., 2017). Cell grown without β-estradiol grow from about 6 to 14 *µ*m, whereas cell grown in 100 nM β-estradiol grow from about 16 to 36 *µ*m (Figure 1). If Cdc25 expression is time dependent, we would expect the level of Cdc25 at various times in the cell cycle would be comparable, independent of how big the cells are. Conversely, if Cdc25 expression is size dependent, we would expect the level of Cdc25 at various cell sizes would be comparable, independent of when in the cell cycle the cells are. We find the latter, with, for instance, cells of 18 *µ*m having approximately the same level of Cdc25 whether they are at the end of G2 in the 3 mM culture or at the beginning of G2 in the 10 mM culture (Figure 1). To quantitate this result, we applied size metric that we have previously described (Bashir et al., 2026), which is the slope of a linear fit to the normalized signal versus size plot, and which is 1.0 for perfectly size-correlated expression and 0 for perfectly size independent expression. We find that the fit to the full Cdc25 dataset is 1.2, whereas the fit to the data for Nhp6, an internal control not expected to vary in concentration with size, is 0.13 (Figure 1). Moreover, we find that the data for each size range falls along the diagonal fit to the full dataset, as expected for size-dependent expression. These results are agree with the similar experiments reported recently (Miller et al., 2023).

**Figure 1.**
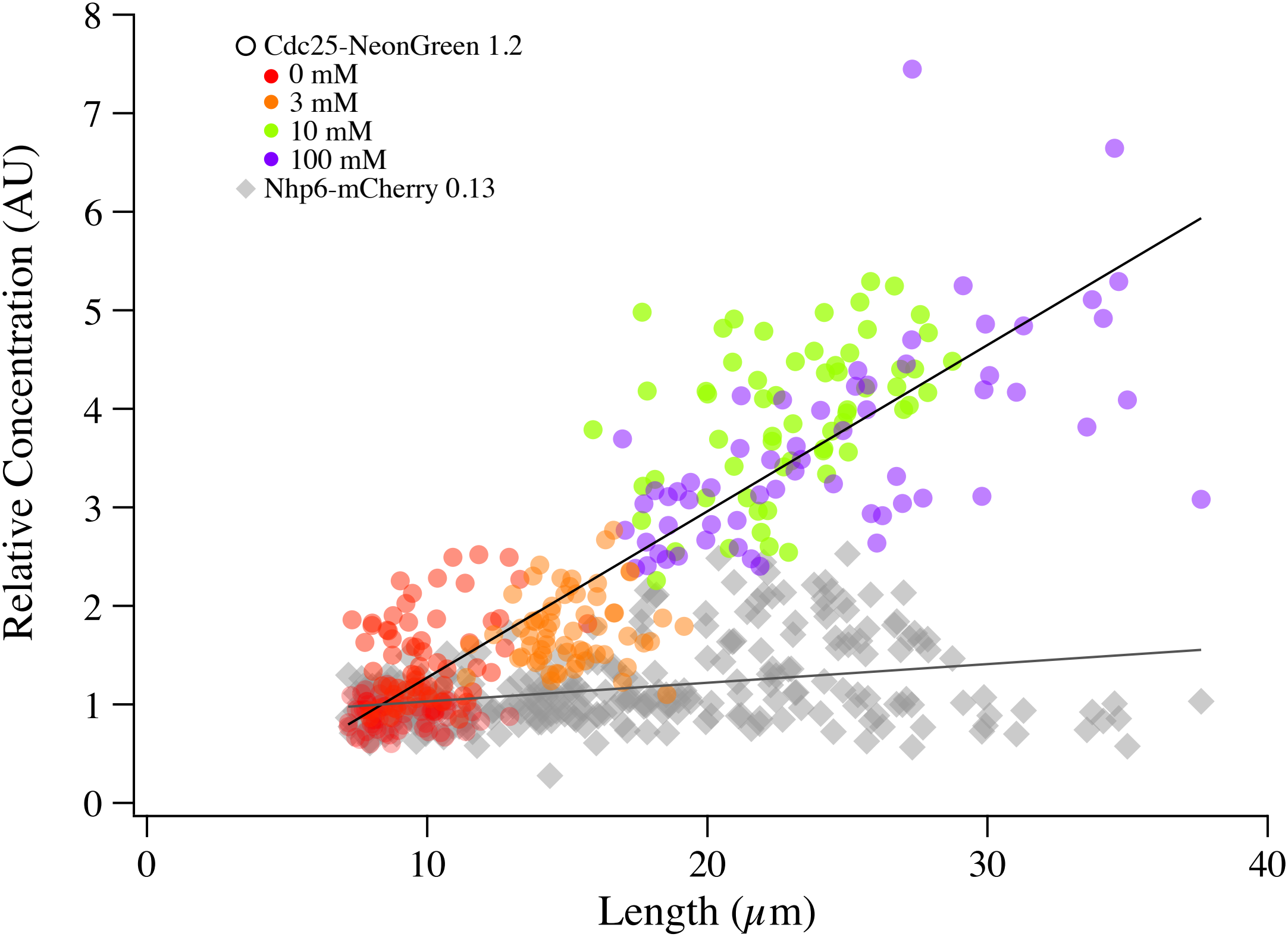
Cdc25 is Expressed in a Size Dependent Manner. *S. pombe* cells expressing Cdc25-NeonGreen and Nhp6-mCherry from their endogenous loci, and carrying a β-estradiol-regulated Wee1 (yFS1078) were grown in varying concentrations of β-estradiol to produce cells ranging from about 6 to 36 *µ*m. Relative Cdc25-NeonGreen and Nhp6-mCherry concentrations were measured fluorescence microscopy. The slope of data is indicated in the legend.

### The *cdc25* Promoter Regulates Size-Dependent Expression

To determine how transcription of *cdc25* is regulated in a size-dependent manner, we tested if the *cdc25* promoter is necessary to drive size-dependent expression. We replaced the endogenous *cdc25* promoter with the *rpb7* promoter, deleting the 1.3 kb of the endogenous *cdc25* promoter and 5’UTR upstream of the *cdc25* start codon. We assayed the expression of Cdc25-NeonGreen from this promoter by fluorescence microscopy. When expressed from the *rpb7* promoter, Cdc25 concentration is not size dependent, demonstrating that regulatory sequences upstream of the *cdc25* open reading frame are necessary for size-dependent expression of Cdc25 (Figures 2A). To test if those sequences reside in the 5’UTR, we replaced the *cdc25* 5’UTR—from the TSS to the *cdc25* start codon—with the 5’UTR of *ade6* (a gene that is expressed at a size independent concentration) in a genomic copy of the *cdc25-NeonGreen* locus integrated ectopically. Replacement of the *cdc25* 5’UTR did not affect the size-dependent expression of Cdc25 (Figure 2B). This result demonstrates that the 5’UTR is not required for such expression, consistent with our previous results (Keifenheim et al., 2017), and suggests the size-dependent expression of *cdc25* is regulated solely by its promoter.

**Figure 2.**
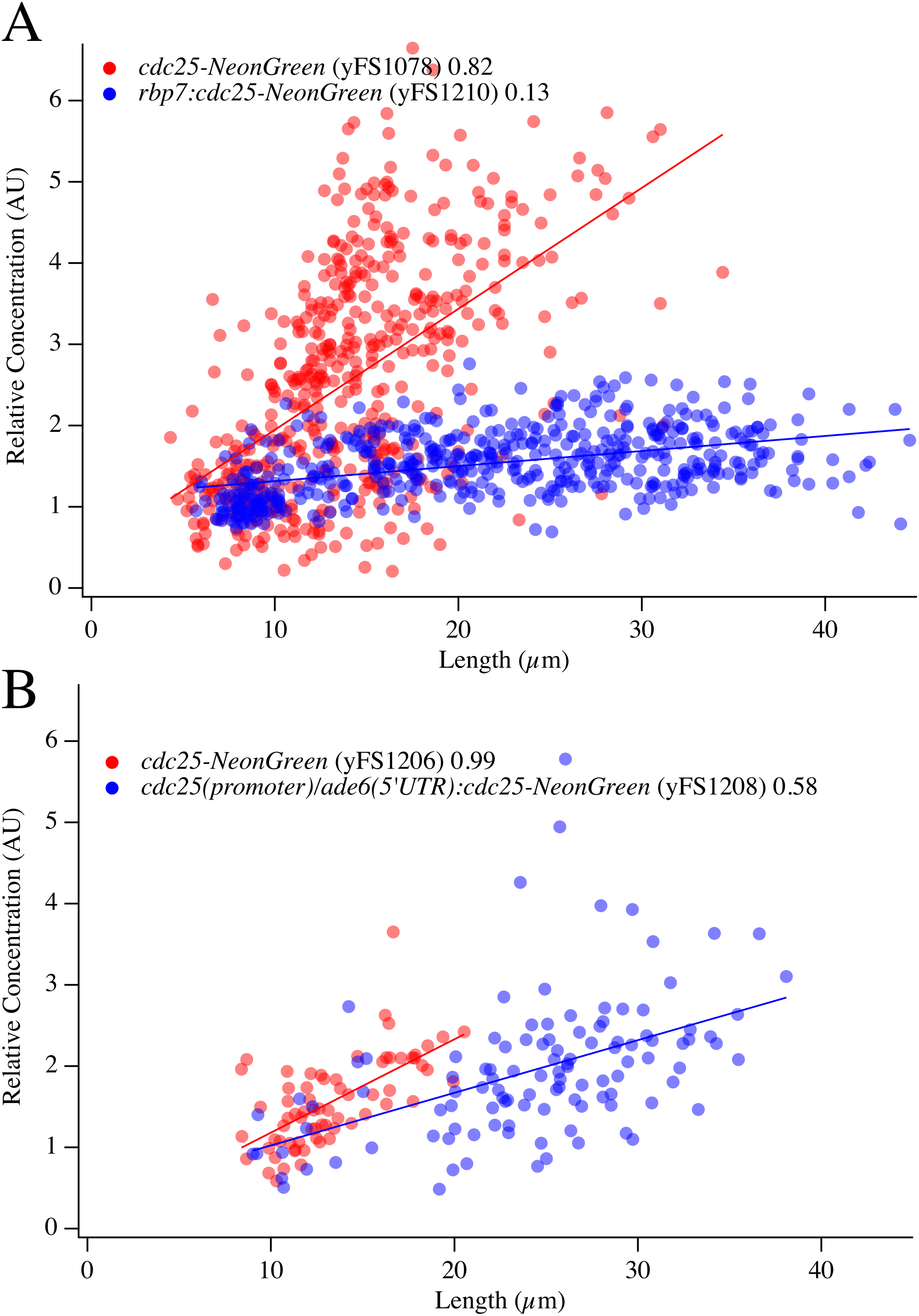
The *cdc25* Promoter Regulates Size-Dependent Expression. A) *S. pombe* cells expressing Cdc25-NeonGreen (yFS1078) or Cdc25-NeonGreen driven by the *rpb7* promoter and 5’UTR (yFS1210) from the endogenous *cdc25* locus, and carrying a β-estradiol-regulated Wee1 were grown in varying concentrations of β-estradiol to produce cells ranging from about 6 to 40 *µ*m. Relative Cdc25-NeonGreen concentrations were measured fluorescence microscopy. The slope of data is indicated in the legend. B) S. *pombe* cells expressing Cdc25-NeonGreen (yFS1206) or Cdc25-NeonGreen driven by the *cdc25* promoter and *ade6* 5’UTR (yFS1208) from an ectopically integrated plasmid, and carrying a β-estradiol-regulated Wee1 were grown in varying concentrations of β-estradiol to produce cells ranging from about 8 to 36 *µ*m. Relative Cdc25-NeonGreen concentrations were measured fluorescence microscopy. The slope of data is indicated in the legend.

### The *cdc25* Promoter Contains Conserved Sequence Motifs and Binds Mitotic Transcription Factors

To accurately identify the *cdc25* promoter in *S. pombe* and related fission yeast, we employed Cap-seq (Gu et al., 2012) to map the *cdc25* TSS in *S. pombe, S. octosporus, S. osmophilus* and *S. japonicus* (Figure 3 and Table 4). The same *S. pombe* TSS has been identified in previous systematic TSS-mapping projects (Li et al., 2015; Thodberg et al., 2019). We used MEME (Bailey and Elkan, 1994) to identify conserved sequence motifs in these promoters and the promoter from *S. cryophilus*, which we inferred by homology. MEME identified a motif resembling a Forkhead-family transcription-factor binding site, which in some cases containing a related motif that is bound by the fission yeast Deb1 zinc-finger transcription factor (Figure 3B). We then explicitly searched these promoters for Forkhead and Deb1 sites using FIMO (Grant et al., 2011). We found a similar distribution on Forkhead and Deb1 sites in the five promoters. In general, there is a Deb1 site about 100 bp up stream of the TSS and a cluster of Forkhead sites between 300 and 500 bp upstream of the TSS. These results are consistent with previous ChIP-seq results that two *S. pombe* Forkhead homologs, Fkh2 and Sep1, Sak1, an RFX transcription factor known to interact with Fkh2, and Deb1 all bind to the Cdc25 promoter (Garg et al., 2015; Skribbe et al., 2025).

**Figure 3.**
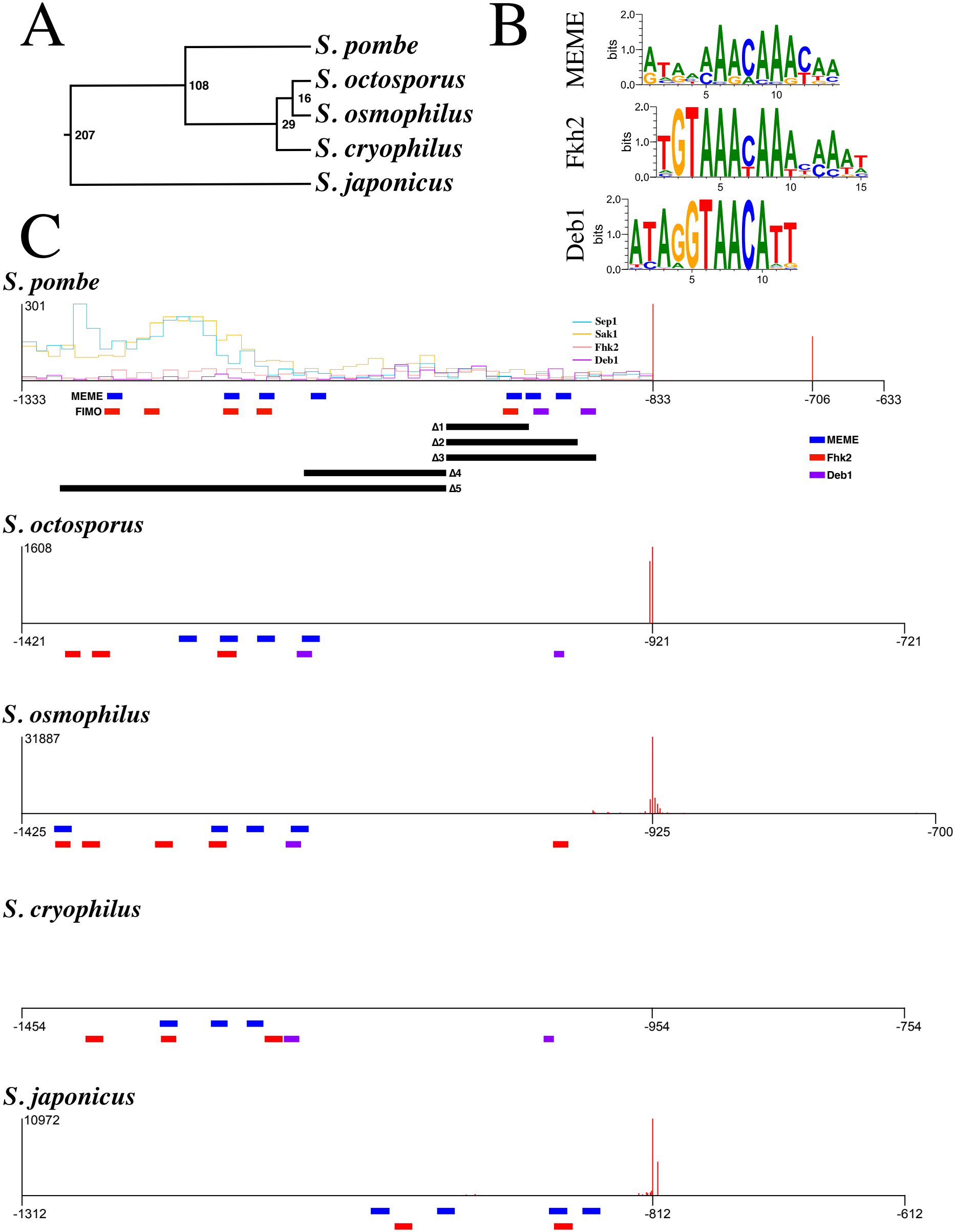
The *cdc25* Promoter Contains Conserved Sequence Motifs. A) A cladogram of the five fission yeast used for this analysis (Brysch-Herzberg et al., 2023). The approximate number of million years since each species diverged is indicated at their branch points. B) The three motifs found in the *cdc25* promoter. MEME is the motif found to be enriched in the *cdc25* promoter. Fkh2 and Deb1 are the motifs inferred by genome-wide ChIP-seq analysis (Skribbe et al., 2025). C) Maps of the five *cdc25* promoters, numbered relative to the *cdc25* ATG. The red bars depict Cap-seq reads, with their scale indicated on the left axis. The *S. cryophilus* TSS was inferred by sequence alignment. The MEME motifs were identified by MEME <https://meme-suite.org/meme/tools/meme> (Bailey and Elkan, 1994). The Fkh2 and Deb1 sites were identified by FIMO <https://meme-suite.org/meme/tools/fimo> (Grant et al., 2011). The *S. pombe* promoter shows relative ChIP-seq signal for Sep1, Sak1, Fkh2 and Deb1 (Skribbe et al., 2025) and the five promoter deletions analyzed in Figure 4.

### *cdc25* Promoter Mutations Disrupt Size-Dependent Expression

To investigate the role of these sequence motifs in the regulation of *cdc25* expression, we deleted sections of the endogenous *cdc25* promoter by Cas9-facilitated genome editing in the *cdc25-NeonGreen* fusion strain and assayed Cdc25 expression by fluorescence microscopy (Figure 4). Deletion of sequence including one (Δ2) or both (Δ3) of the proximal Deb1 sites abrogates the size dependence of Cdc25 expression. Likewise, deletion sequence including of one (Δ4) or all (Δ5) of the distal Forkhead sites also abrogates the size dependence of Cdc25 expression.

**Figure 4.**
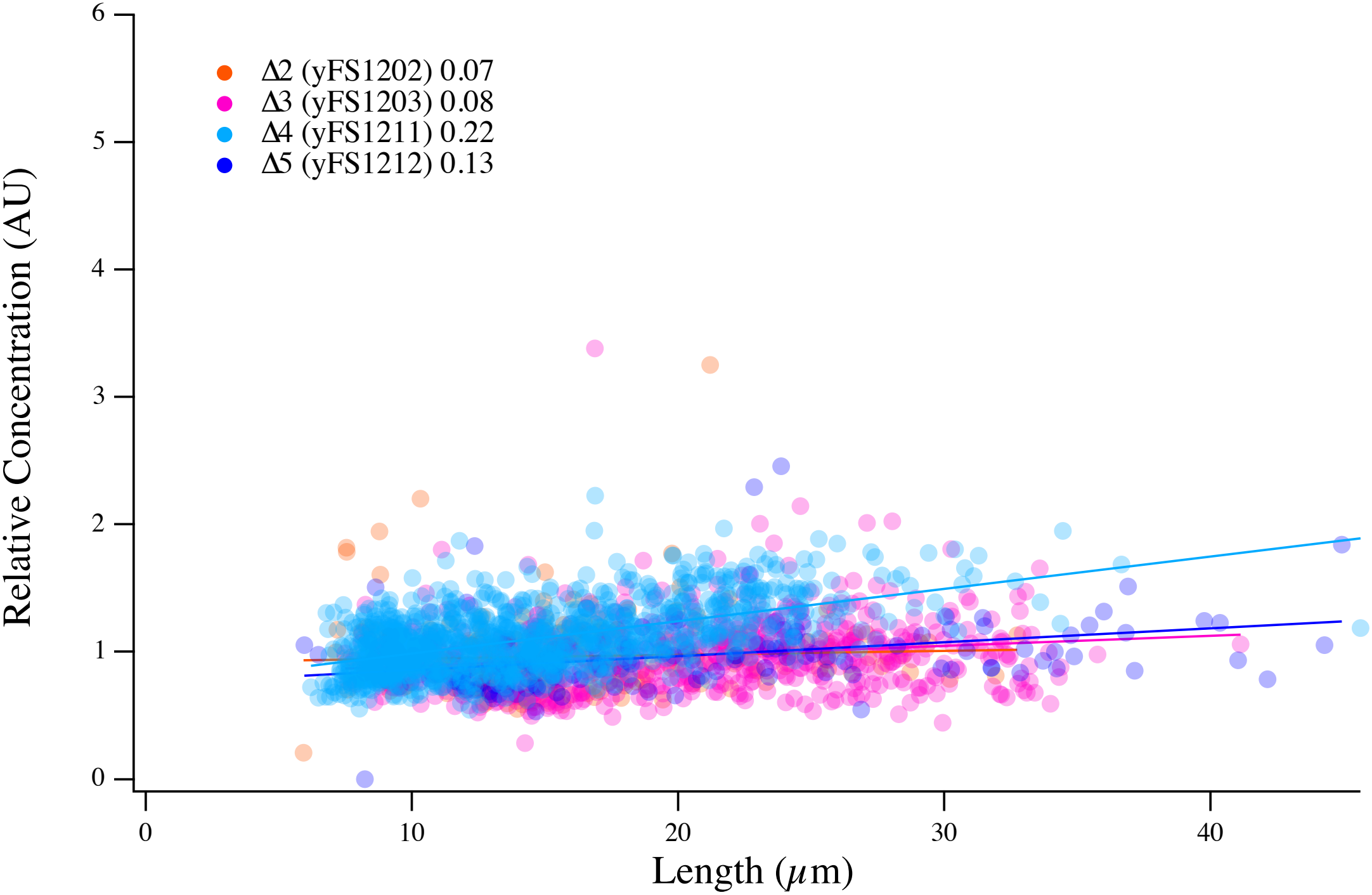
*cdc25* Promoter Mutations Disrupt Size-Dependent Expression. A) *S. pombe* cells expressing Cdc25-NeonGreen driven by the WT (yFS1078) or mutant (yFS1202, yFS1203, yFS1211, yFS1212) promoters from the endogenous *cdc25* locus, and carrying a β-estradiol-regulated Wee1 were grown in varying concentrations of β-estradiol to produce cells ranging from about 6 to 40 *µ*m. Relative Cdc25-NeonGreen concentrations were measured fluorescence microscopy. The slope of data is indicated in the legend.

### Fkh2 and Sep1 are Required for Size-Dependent Expression of *cdc25*

To investigate the role the putative *cdc25* transcription factors in the regulation of *cdc25* expression, we deleted either *fkh2* or *sep1* in the *cdc25-NeonGreen* fusion strain and assayed Cdc25 expression by fluorescence microscopy (Figure 4). Deletion either *fkh2* or *sep1* abrogates the size dependence of Cdc25 expression.

## Discussion

Cdc25 is unusual in that its concentration increases proportionally with cell size (Keifenheim et al., 2017). Here we show that Cdc25 expression is directly regulated by cell size, as apposed to accumulating over time as cell grow (Figure 1). We decoupled the correlation between size and time during a normal cell cycle by growing asynchronous cultures in different size ranges, such that a range of sizes is represented in the full dataset that do not correlative with the amount of time cells have been in the cell cycle. We find that the lever of Cdc25 expression correlates with cell size, not cell-cycle time. In particular, cells of around 18 *µ*m in length have a similar level of Cdc25 expression, independent of whether they are early or late in the cell cycle.

To understand how this size dependence is achieved, we investigated the sequence elements required for Cdc25 size-dependent expression. We found that Cdc25’s size dependence requires sequences upstream of its ATG (Figure 2A), but does not require its 5’UTR (Figure 2B). These results implicate the *cdc25* promoter in its size dependent expression. We have been unable to directly test if the *cdc25* promoter is sufficient for size-dependent expression because the fluorescent reporter we have used, NeonGreen, has a half life longer than the fission yeast cell cycle. So, when expressed alone from the *cdc25* promoter it accumulates to high levels that average out any potential size dependence within the cell cycle. When fused to Cdc25, Cdc25’s short half life (Keifenheim et al., 2017) destabilizes NeonGreen, allowing cell-size expression to be assayed. We have been unable to destabilize NeonGreen with other degrons to test the size dependence of the *cdc25* promoter in the absence of the destabilizing N-terminal domain of the *cdc25* ORF. Nonetheless, the requirement for the *cdc25* promoter implies that Cdc25 size-dependent expression is regulated at the level of transcriptional initiation.

The conclusion that Cdc25 expression is regulated at the level of transcriptional initiation is supported by the fact that we have identified conserved transcription-factor binding sites and transcription factors that bind them to be required for size-dependent expression. Comparing the *cdc25* promoters of five fission yeast species (Figure 3A), we identified a conserved motif reminiscent of a Forkhead-family transcription-factor binding site (Figure 3B). This result is consistent with the previous reports that two *S. pombe* Forkhead transcription factors, Fkh2 and Sep1, bind the *cdc25* promoter (Garg et al., 2015), and that Fkh2 and Sep1 regulate mitotic trancription, including *cdc25* (Buck et al., 2004; Rustici et al., 2004; Oliva et al., 2005). More recent, genome-wide, ChIP-seq analysis has identified four transcription factors that bind to the *cdc25* promoter—Fkh2, Sep1, Deb1 and Sak1, the later of which is know to interact with the two Forkhead factors (Garg et al., 2015)—and allowed inference of their binding sites (Skribbe et al., 2025). Fkh2, Sep1 and Sak1 are associated with closely related motifs, whereas Deb1 is associated with a less-closely related motif, although one that is also included in the conserved motifs that we identified (Figure 3B). Explicitly searching the fission year *cdc25* promoters for Fkh2 and Deb1 sites, we found a conserved pattern of motifs (Figure 3C). In general, a proximal Deb1 motif is found within a bout 100 bp of the TSS, and a distal cluster of Fkh2/Sep1/Sak1 motifs are found about 300 bp from the TSS. The pattern is weaker in *S. japonicus*, the most distantly related fission yeast (Figure 3A).

We tested the role of these motifs in the *S. pombe* promoter by analyzing the effect of deleting a subset of them of Cdc25 expression (Figure 4). Deletion of one or more proximal Deb1 motifs or one or more distal Fkh2/Sep1/Sak1 sites abrogates size-dependent expression of Cdc25. To quantitate size dependence we use a metric that is the slope of the normalized data (Bashir et al., 2026). A slope of 1 is perfectly size dependent; a slope of 0 is perfectly size independent. This metric cleanly distinguished between strains that we interpret as size dependent (with results from 0.58 to 1.24) and those we interpret as size independent (with results from 0.06 to 0.22).

We also tested the roles of Fkh2 and Sep1, the two non-essential transcription factors predicted to bind these sites. Loss of either Fkh2 or Sep1 abrogates the size-dependent expression of Cdc25 (Figure 5). We have not investigated the role of Sak1 or Deb1 because both are essential.

**Figure 5.**
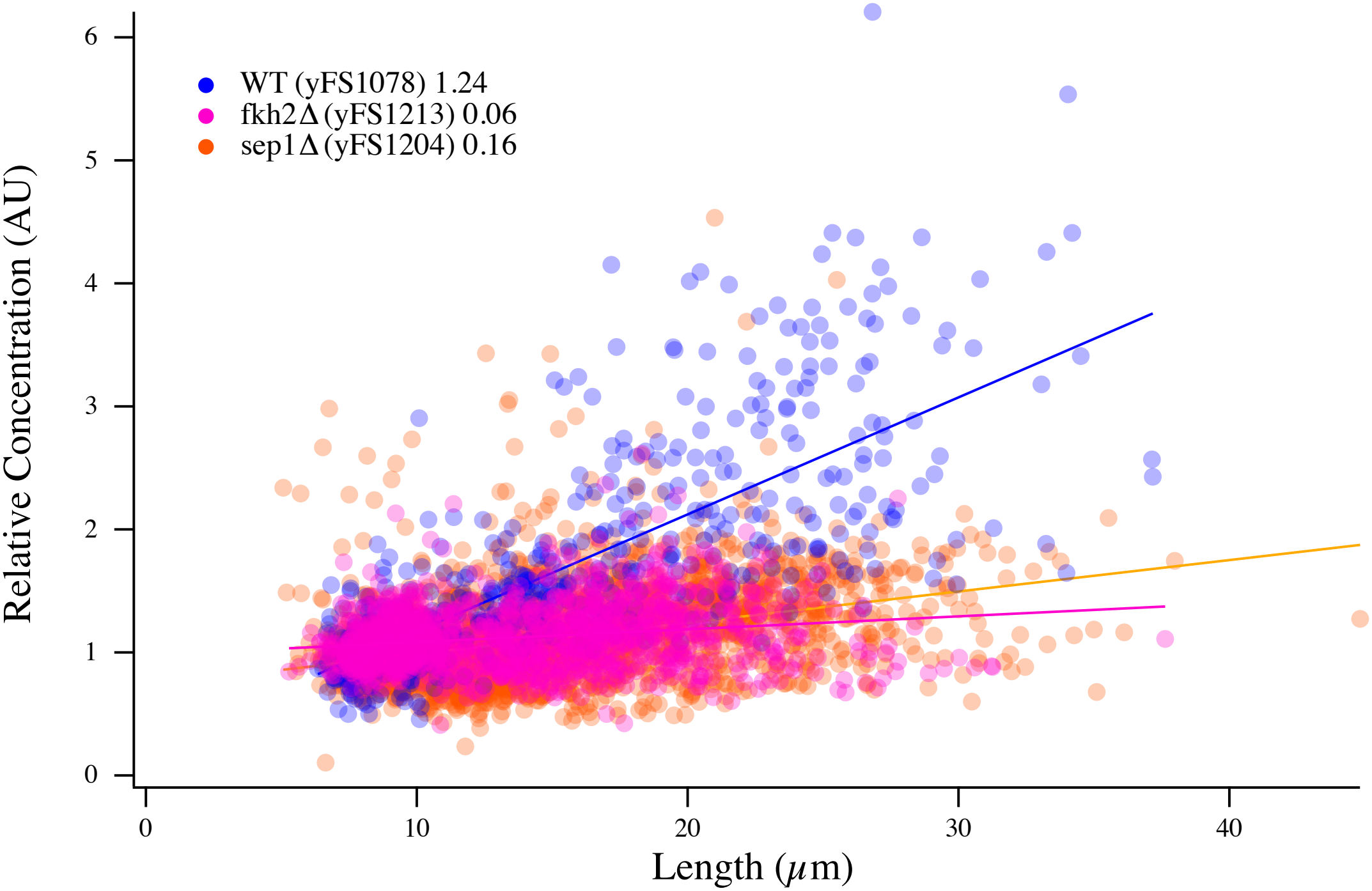
Fkh2 and Sep1 are Required for Size-Dependent Expression of *cdc25*. A) *S. pombe* cells expressing Cdc25-NeonGreen from the endogenous *cdc25* locus in a WT (yFS1078), *fkh2* or *sep1*, and carrying a β-estradiol-regulated Wee1 were grown in varying concentrations of β-estradiol to produce cells ranging from about 6 to 36 *µ*m. Relative Cdc25-NeonGreen concentrations were measured fluorescence microscopy. The slope of data is indicated in the legend.

Taken together, our results suggest a model in which Fkh2 and Sep1 collaborate to effect size-dependent activity of the *cdc25* promoter. Sep1 is an activator of mitotic transcription, whereas Fkh2 is a repressor. So it is possible to imagine that the balance between there respective activities changes in a sizes-dependent manner. However, they also regulate dozens of other mitotic transcripts (Buck et al., 2004; Rustici et al., 2004; Oliva et al., 2005), none of which are size-dependent (data not shown). Therefore, there is something specific about the architecture of the *cdc25* promoter that imparts size dependence on *cdc25*.

Budding yeast Whi5 is also regulated by Forkhead-family transcription factors, however, in that case, they regulate sub scaling of the promoter, not super scaling (Kim et al., 2026). How these transcription factors can effect subscaling in one yeast and superscaling in another is an intriguing question.

## Methods

### Plasmid and Strain construction

Plasmids and strains were created and maintained using standard approaches (Forsburg and Rhind, 2006). Cultures were grown in YES at 30°C, unless otherwise noted. Strains, plasmids and primers used in this study are listed in Tables 1, 2 and 3, respectively.

**Table 1:** Strains used GET FULL GENOTYPES.

| **Strain** | **Genotype** | **Source** |
|---|---|---|
| FY32248 | h- sep1::ura4 | NBRP/YGRC |
| FY32550 | h+ fkh2::kanMX ade6? | NBRP/YGRC |
| yFS275 | *S. japonicus* wild type | Lab stock |
| yFS286 | *S. octosporus* wild type | Lab stock |
| yFS387 | *S. cryophilus* wild type | Lab stock |
| yFS1077 | *S. osmophilus* wild type |  |
| yFS1078 | h- leu1-32 ura4-D18 ade6-216? cdc25-NeonGreen (hygMX) nph6-mCherry (ura4) ZEV:wee1 (kanMX) leu1::pFS461(adh1:ZEV leu1) | (Keifenheim et al., 2017) |
| yFS110 | h- leu1-32 ura4-D18 ade6-216 his7-366 | Lab stock |
| yFS1107 | h+ leu1-32 ura4-D18 his7-366::pFS574(cdc2:ZEV his7) ZEV:wee1 (kanMX) | (Bashir et al., 2026) |
| yFS1202 | h- leu1-32 ura4-D18 ade6-216 cdc25Δ2:cdc25-NeonGreen (hygMX), ZEV:wee1 (kanMX) leu1::pFS461(adh1:ZEV leu1) | This work |
| yFS1203 | h- leu1-32 ura4-D18 ade6-216 cdc25Δ3:cdc25-NeonGreen (hygMX) ZEV:wee1 (kanMX) leu1::pFS461(adh1:ZEV leu1) | This work |
| yFS1204 | h- leu1-32 ura4-D18 ade6-216 sep1::ura4 cdc25-NeonGreen (hygMX) ZEV:wee1 (kanMX) leu1::pFS461(adh1:ZEV leu1) | This work |
| yFS1206 | h+ leu1-32::pFS585 (cdc25-NeonGreen leu1) ura4-D18 pWAU-50(adh1:wee1-50 ura4) | This work |
| yFS1208 | h+ leu1-32::pFS587 (cdc25/ade6:cdc25-NeonGreen leu1) ura4-D18 pWAU-50(adh1:wee1-50 ura4) | This work |
| yFS1209 | h- leu1-32 ura4-D18 ade6-210 his7-366 rpb7:cdc25 (kanMX) | This work |
| yFS1210 | h leu1-32 ura4-D18 rpb7:cdc25-NeonGreen (kanMX) (hygMX) ZEV:wee1 (kanMX) leu1::pFS461(cdc2:ZEV his7) | This work |
| yFS1211 | h- leu1-32 ura4-D18 ade6-216 cdc25Δ4:cdc25-NeonGreen (hygMX) ZEV:wee1 (kanMX) leu1::pFS461(adh1:ZEV leu1) | This work |
| yFS1212 | h- leu1-32 ura4-D18 ade6-216 cdc25Δ5:cdc25-NeonGreen (hygMX), ZEV:wee1 (kanMX) leu1::pFS461(adh1:ZEV leu1) | This work |
| yFS1213 | h- leu1-32 ura4-D18 ade6-216 fkh2::ura4 cdc25-NeonGreen (hygMX) ZEV:wee1 (kanMX) leu1::pFS461(adh1:ZEV leu1) | This work |
| yFS1214 | h- leu1-32 ura4-D18 ade6-210 his7-366 rpb7:cdc25-NeonGreen (kanMX) (hygMX) | This work |
| yFS145 | h+ leu1-32 ura4-D18 pWAU-50(adh1:wee1-50 ura4) | (Russell and Nurse, 1987) |

Strains are *S. pombe* unless otherwise noted.

**Table 2:**
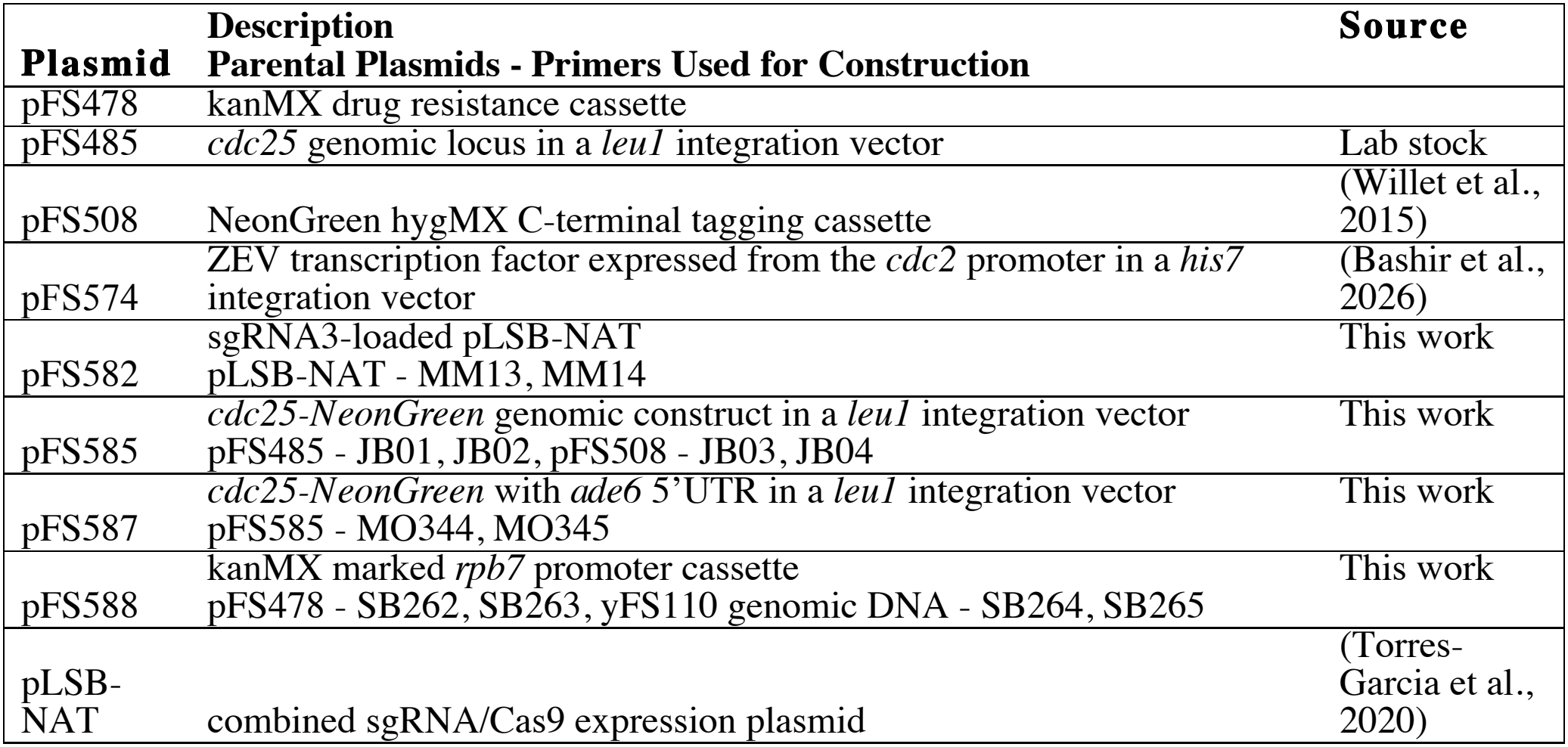
Plasmids used.

**Table 3:**
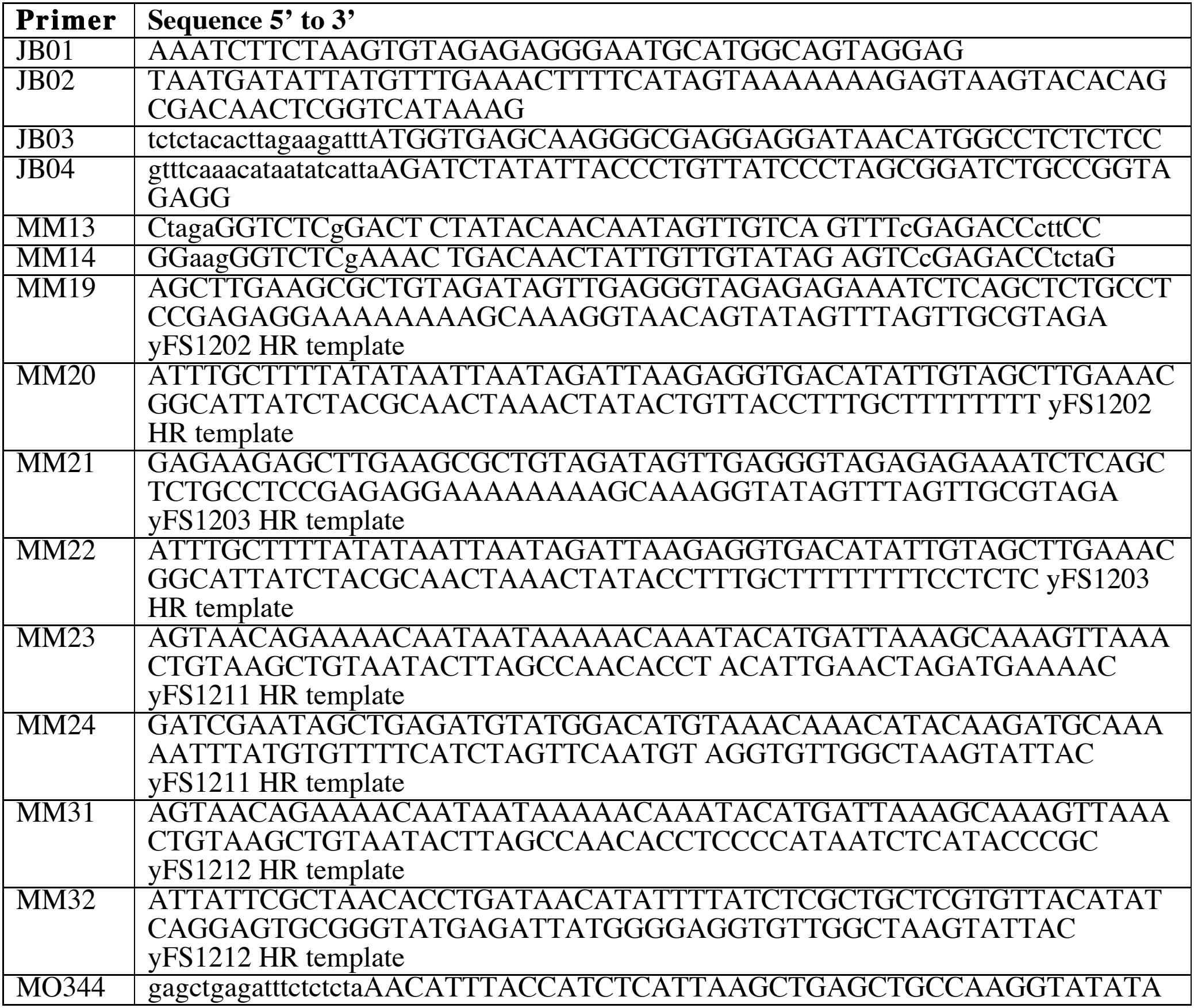
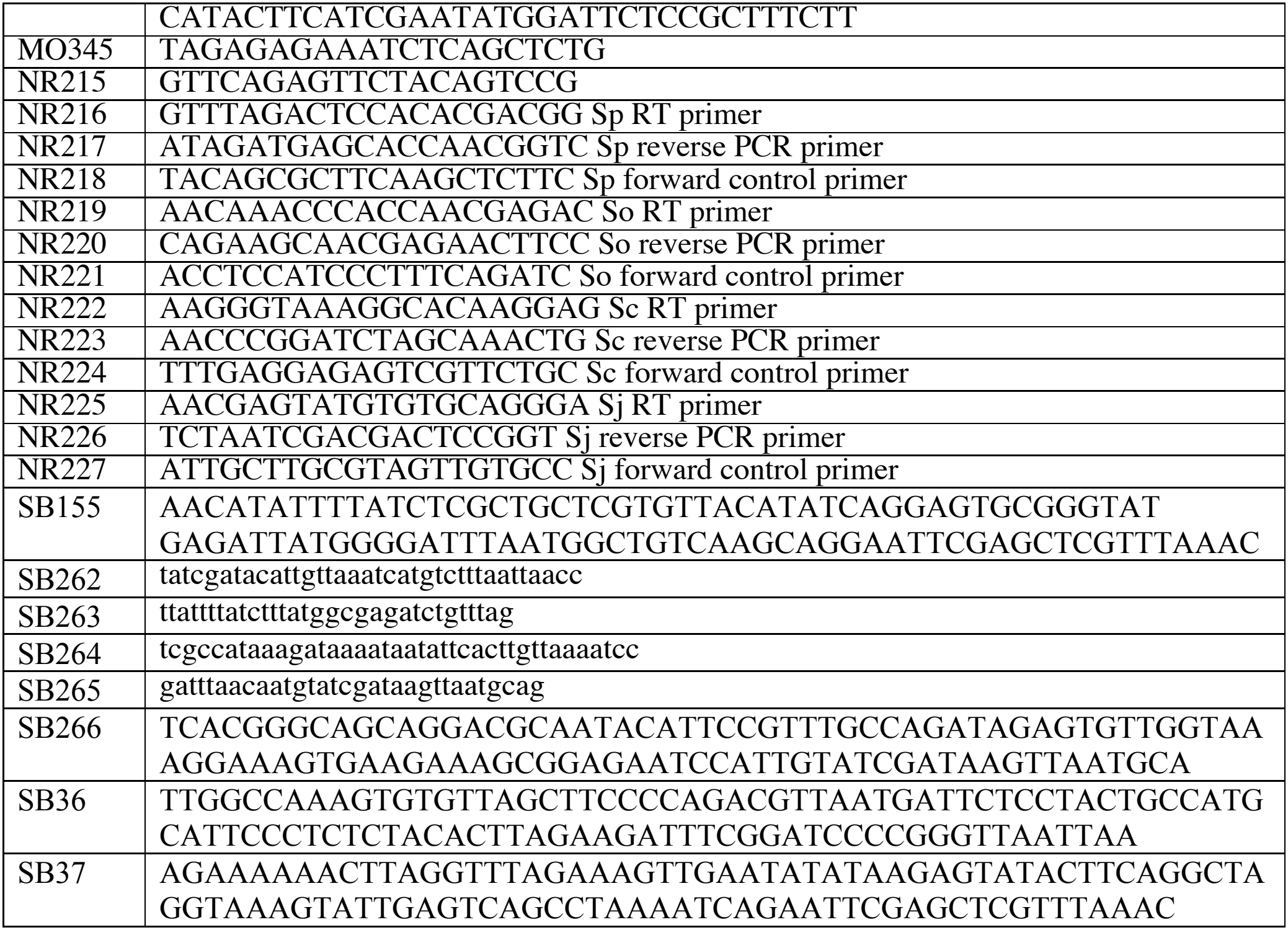
Primers Used.

**Table 4:**
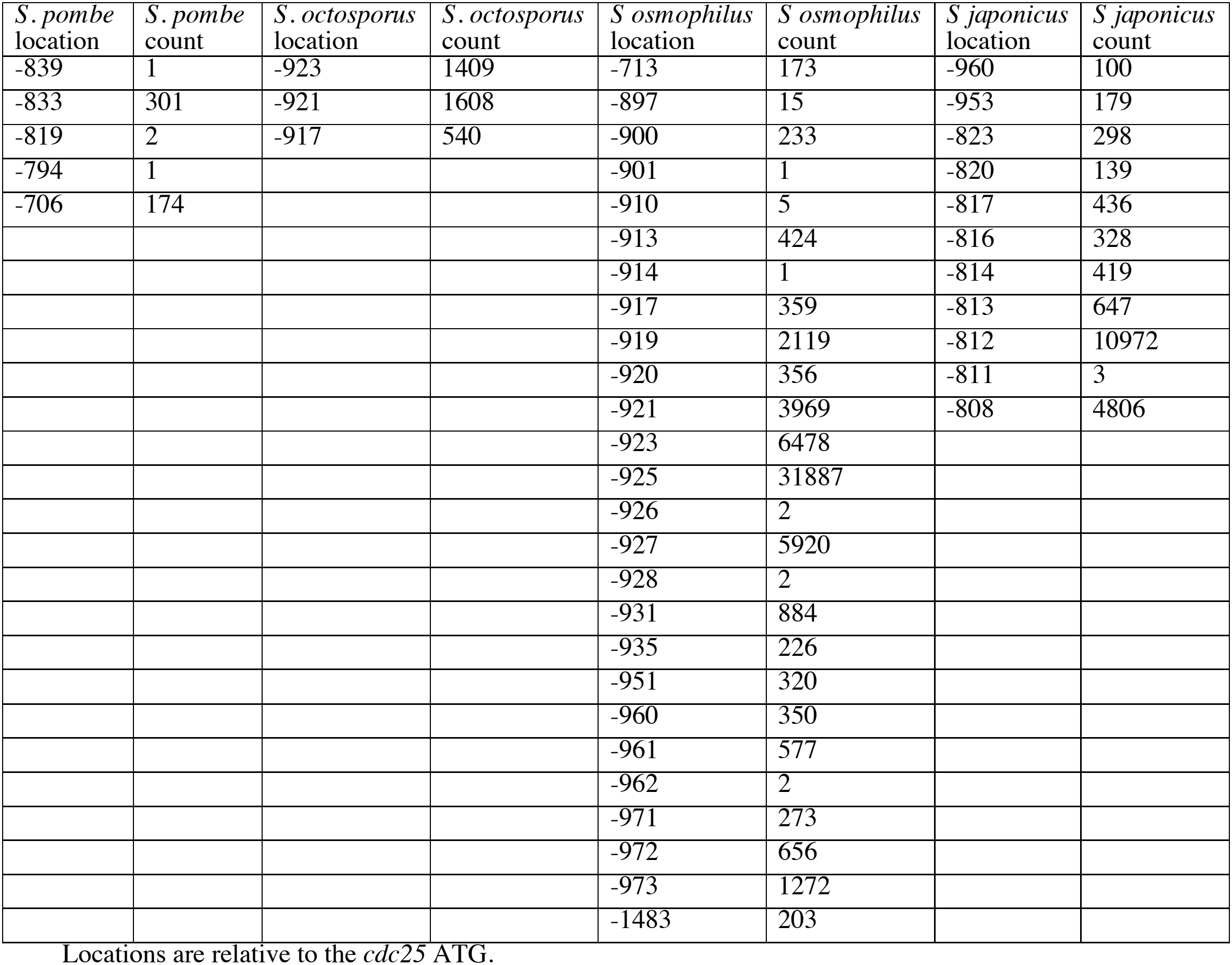
Cap-Seq Reads.

pFS582 was created by the Golden Gate approach, following the manufacturer’s instructions (NEB E1601). Briefly, the insert was created by annealed 10 *µ*l of 100 *µ*M MM13 and MM14. Double-stranded DNA was isolated using a Monarch DNA Cleanup Kit (NEB T1030) cloned into pLSB-NAT. pFS585, pFS587 and pFS588 were created by Gibson Assembly using Phusion HF per manufacturer’s instructions (NEB M0530, E2611S), as described in Table 2. All plasmids were confirmed by sequencing (Plasmidsaurus).

The pFS585 and pFS587 *cdc25* genomic constructs were integrated into yFS145 to create yFS1206 and yFS1208, respectively.

The *fkh2* (yFS1213) and *sep1* (yFS1204) deletion strains were created by crossing FY32550 and FY32248 to yFS1078.

The *cdc25* promoter was replaced by the *rpb7* promoter by PCR-based N-terminal tagging to create yFS1209. A kanMX-marked *rpb7* promoter cassette was amplified from pFS588 with primers SB124 and SB155 and transformed into yFS110.

The *rpb7:cdc25* allele was tagged by PCR-based C-terminal tagging to create yFS1214. The NeonGreen-Hyg cassette was amplified from pFS508 with primers SB36 and SB37 and transformed into yFS1209. yFS1210 was created by a cross between yFS1107 and yFS1214.

### Fluorescent Microscopy

1 OD of mid-log phase cells were pelleted, fixed in 250 *µ*l of 100% methanol and rehydrated in 10 *µ*l of water. Cells were imaged by widefield fluorescence microscopy using a DeltaVision or Leica MICA microscope. Images were analyzed using pomBseen (Ohira and Rhind, 2023). To increase the range of sizes, *ZEV:wee1* cells were grown in 0, 3, 10, 30, or 100 nM of beta estradiol (Ohira et al., 2017). Alternatively, *adh1:wee1-50* cells were grown at 28°C, 30°C or 32°C (Russell and Nurse, 1987). Size dependence was quantitated by determining the slope of the normalized data (Bashir et al., 2026). A slope of 1 is perfectly size dependent; a slope of 0 is perfectly size independent; a slope of greater than 0.5 is interpreted as size dependent.

### Cap-Seq

Total RNA was prepared from 10 ODs of *S. pombe* (yFS110), *S. octosporus* (yFS286), *S. osmophilus* (yFS1077), *S. cryophilus* (yFS387), and *S. japonicus* (yFS275) by mechanical disruption with zirconia beads (Biospec 11079105Z) in TRIzol (Ambion 15596026). Chloroform (1/5 vol.) was added to the lysate and the lysate was separated by centrifugation at 12 kg for 15 minutes. RNA was precipitated from the aqueous phase with 1 vol. isopropanol, recovered by centrifugation at 12 kg for 10 minutes, washed twice with 75% ethanol, and resuspended in 40 *µ*l of RNase-free water. 4 *µ*g of total RNA was treated with 3 *µ*l Terminator exonuclease (Lucigen TER51020) per manufacturer’s instructions to remove uncapped RNA. 3 *µ*l DNase I (NEB M0303S), 5 *µ*l CIP (NEB M0290S), 1 *µ*l RNaseOUT (Thermo fisher 10777019), 10 *µ*l 10x DNase I buffer and water to 100 *µ*l was added followed by incubation at 37°C for 1 hour. The resulting mRNA-enriched product was purified using RNA Clean and Concentrator 5 (Zymo Research R1015) and eluted with 34 *µ*l water. The mRNA was then treated with Tobacco decapping enzyme (Enzymax 87) per manufacturer’s instructions. The decapped mRNA was again cleaned using RNA Clean and Concentrator 5 and eluted with 8 *µ*l water. 1 *µ*l of 100 *µ*M 5’ RNA adapter (GUUCAGAGUUCUACAGUCCGACGAUC) was ligated to 8 *µ*l of decapped mRNA with 1 *µ*l T4 RNA ligase (NEB M0204S) in a final volume of 20 *µ*l 1x T4 RNA ligase buffer including 5 *µ*l PEG 8000, 1 *µ*l 10 mM hexamine chloride and 2 *µ*l 10 mM ATP incubation overnight at 16°C, along with a parallel no-ligase control sample. The next day, the samples were cleaned using RNA Clean and Concentrator 5 and eluted with 11 *µ*l water. The resulting adapter-ligated mRNA was reverse transcribed with Superscript III (Thermo fisher 18080093) following manufacturer’s instructions, and using 0.5 *µ*l of 100 *µ*M gene-specific primer (Table 3). The RT mix was incubated at 15°C for 15 min, 25°C for 15 min, 37°C for 15 min, 50°C for 30 min, and then 85°C for 5 min. Remaining RNA was removed by adding 1 *µ*l RNase H (NEB M0297S) and incubating at 37°C for 20 min. The resulting cDNA was amplified using NR215 and a species-specific reverse primer (Table 3), and amplicon sequenced (Genewiz Amplicon-EZ). The specificity of the cDNA was confirmed comparison to the RNA-ligase minus controls.

### Promoter Motif Analysis

Sequences 1 kb upstream from the *cdc25* ATG was downloaded for each species from the Schizosaccharomyces Orthogroup Resource <https://www.sogweb.org> (Jia et al., 2026). Enriched motifs were identified with MEME using default settings <https://meme-suite.org/meme/tools/meme> (Bailey and Elkan, 1994). Fkh2 and Deb1 motifs, as determined by genome-wide ChIP-seq (Skribbe et al., 2025), were identified with FIMO using default settings <https://meme-suite.org/meme/tools/fimo> (Grant et al., 2011). Motif logs were created with WebLogo 3 <https://weblogo.threeplusone.com> (Crooks et al., 2004).

### Cas9 Genome Editing

Mutations were made in the *cdc25* promoter region to create yFS1202, yFS1202, yFS1203, yFS1211, and yFS1212 using SpEDIT (Torres-Garcia et al., 2020). A suitable sgRNA was designed using CRISPR4P (Rodríguez-López et al., 2016). Homologous recombination (HR) repair templates were designed to contain the desired mutation within the *cdc25* promoter within 80 base pairs of sequence surrounding the Cas9 cut site and a mutation disrupting the PAM sequence. HR templates were generated by elongation of 3’-annealed oligos (Table 3). *S. pombe* cells were transformed with 200 ng of pFS582 and 250-1000 ng of HR template via electroporation. Cells were plated on YES, incubated overnight, and replica plated onto NAT. NAT resistant colonies were screened by colony PCR and sequencing.

## Data and Reagent Availability

Sequence data, plasmids and strains are available upon request.

## Acknowledgements

We are grateful to the following colleagues for their contributions to this work. Christiana Baer and the Sanderson Center for Optical Experimentation (SCOpE) provided access to, and technical support for, the DeltaVision and MICA microscopes. Snezhka Oliferenko provided a Nhp6-mCherry expressing strain. Strains for this work were obtained from the National BioResource Project/Yeast Genetic Resource Center (NBRP/YGRC). This work was supported by NIGMS R01 GM134300 and R35 GM148359 to NR.

